# Functional Architecture of Microstructurally Defined Cortical Communities

**DOI:** 10.64898/2026.12.07.771831

**Authors:** Sakshi Singh, Shilpa Dang

## Abstract

Cortical microstructure and functional connectivity provide complementary perspectives on the organisation of the human cortex, yet the functional architecture of communities defined by intracortical microstructural similarity remains insufficiently characterised. Here, we investigated this organisation using multimodal MRI data from 50 healthy adults in the MICA-MICs dataset. Group-level microstructural profile covariance (MPC) matrices were decomposed into gradients, and gradient-informed community detection identified two cortical communities. Resting-state functional connectivity was estimated across 400 cortical regions, and community-level connectivity, canonical functional network composition and graph-theoretical properties were examined. We further assessed independent associations of participation coefficient and within-network degree with quantitative T1 (qT1) across 14 cortical depths, and characterised community cytoarchitecture using the von Economo re-classification. Both communities exhibited preferential within-community functional connectivity despite spanning multiple canonical functional networks. They also showed distinct topological profiles: one had higher participation coefficient, whereas the other showed higher within-network degree and local efficiency. Participation coefficient and within-network degree were associated with qT1 in depth-dependent patterns, and the communities differed in cytoarchitectural composition. These findings indicate that communities defined by intracortical microstructural similarity exhibit distinct functional organisation across conventional network boundaries. Integrating functional topology, depth-dependent qT1 and cytoarchitecture provides a complementary framework for characterising human cortical organisation.

## Introduction

The human cerebral cortex exhibits a complex functional architecture characterised by distributed patterns of connectivity that support specialised and integrated information processing. Resting-state functional connectivity has revealed a reproducible organisation of the cortex into large-scale functional networks, including visual, somatomotor, attention, control and default mode systems (Thomas Yeo et al. 2011; Schaefer et al. 2018). These networks provide an important framework for understanding the functional organisation of the cortex. However, cortical organisation is not exclusively defined by functional connectivity. Regional variations in cortical microstructure, including differences in laminar architecture and myeloarchitecture, provide an additional dimension of cortical organisation that may relate to, but is not necessarily constrained by, conventional functional network boundaries (Barbas and Rempel-Clower 1997; Paquola et al. 2019).

Recent advances in quantitative neuroimaging have enabled the characterisation of cortical microstructure through intracortical profiles sampled across cortical depth. Microstructural (MS) profile similarity provides a framework for quantifying the similarity of intracortical MS profiles between cortical regions, thereby revealing large-scale patterns of microstructural organisation (Paquola et al. 2019). Gradient-based analyses of MS similarity pattern have identified continuous axes of microstructural differentiation extending across the cortex, broadly reflecting transitions from primary sensory regions towards higher-order association and limbic territories (Paquola et al. 2019). Notably, microstructural and functional gradients become increasingly dissociated in transmodal regions, suggesting that the relationship between cortical microstructure and functional organisation is not necessarily one-to-one. Although these continuous gradients capture broad patterns of cortical differentiation, identifying discrete communities of regions with similar MS profiles may provide a complementary framework for examining their functional organisation. In particular, it remains unclear whether these communities exhibit preferential within-community functional connectivity and whether they are characterised by distinct patterns of functional topology.

The functional architecture of cortical regions can be further characterised through their patterns of functional segregation and integration (Tononi 1996; Cohen and D’Esposito 2016). Graph-theoretical approaches provide complementary measures of these properties, including local and global efficiency, within-network degree and participation coefficient, which characterises the distribution of a region’s connections across functional networks (Rubinov and Sporns 2010; Sporns 2013). While within-network degree reflects the extent of a region’s involvement in its own functional network, participation coefficient captures its participation across network boundaries. These measures therefore provide complementary perspectives on the functional roles of cortical regions. Examining their relationship is important for determining whether they capture overlapping or distinct aspects of functional topology and how these properties relate to underlying cortical microstructure.

Cortical microstructure also varies across cortical depth, reflecting differences in tissue composition and laminar organisation (Paquola et al. 2019). Quantitative T1 (qT1) relaxometry provides a tissue-sensitive measure of these variations in vivo. Although qT1 is sensitive to myelin-related tissue properties, it is also influenced by water content and other macromolecular components and therefore should not be considered a specific measure of myelin (Piredda et al. 2021; Van Der Weijden et al. 2023). Relating depth-dependent qT1 profiles to functional topology may help characterise how tissue properties across cortical depth are associated with the functional organisation of cortical regions. Furthermore, cytoarchitectonic classifications based on laminar differentiation offer a complementary histological perspective on cortical organisation. In particular, a reanalysis of von Economo micrographs distinguishes cortical types according to their laminar characteristics, providing a framework for examining the cytoarchitectural composition of microstructurally defined communities (García-Cabezas et al. 2020).

Previous studies have linked functional connectivity and graph-theoretical properties to cortical laminar organisation and cytoarchitecture. For example, Wylie et al. (Wylie et al. 2015) demonstrated an association between between-network connectivity and the absence of a distinct granular layer IV, while Vértes et al. (2016) related inter-modular connectivity to gene-expression profiles associated with supragranular layers. Other studies have examined relationships between graph-theoretical properties and cortical architecture (Zhang et al. 2020; Meng et al. 2022), while more recent work has investigated functional connectivity across cortical depths using multilayer network approaches (Kotlarz et al. 2023). In addition, recent work integrating cytoarchitecture, structural connectivity and functional organisation within the default mode network has highlighted the anatomical heterogeneity of regions belonging to the same functional network (Paquola et al. 2025). However, how communities defined by intracortical microstructural similarity are functionally organised, whether they exhibit preferential within-community connectivity, and how their functional topological properties relate to qT1 profiles across cortical depths remain insufficiently characterised. Furthermore, whether these communities exhibit distinct cytoarchitectural compositions has received limited attention. An integrated investigation of these properties may therefore provide a more comprehensive characterisation of the functional architecture of microstructurally defined cortical communities.

In the present study, we investigated the functional architecture of microstructurally defined cortical communities using multimodal MRI data from the MICA-MICs dataset (Royer et al. 2022). First, we identified cortical communities based on MS similarity using gradient decomposition and community detection. We then examined whether these communities exhibited preferential within-community functional connectivity and characterised their functional architecture through their representation across canonical functional networks and graph-theoretical properties. To investigate the relationship between functional topology and intracortical microstructure, we examined the independent associations of participation coefficient and within-network degree with qT1 across 14 cortical depths, separately for each community. Finally, we characterised the cytoarchitectural composition of the communities using the von Economo classification. By integrating functional connectivity, graph-theoretical properties, depth-dependent qT1 profiles and cytoarchitectural information, this study provides a complementary characterisation of the functional architecture of cortical communities defined by microstructural similarity.

## Methods

### Participants and multimodal MRI data

We analysed pre-processed multimodal MRI data from the publicly available MICA-MICs dataset release (Royer et al. 2022), comprising 50 healthy adults (23 females; age: 29.54 ± 5.62 years). From the multimodal dataset, we used resting-state functional MRI (rs-fMRI) and quantitative T1 data. Participants had no reported history of neurological or psychiatric illness. The original study was approved by the Ethics Committee of the Montreal Neurological Institute and Hospital (approval no. 2018–3469), and all participants provided written informed consent, including consent for anonymised data sharing.

Resting-state functional MRI data were pre-processed using AFNI and FSL, including removal of the first five volumes, motion and distortion correction, ICA-FIX denoising, and motion-spike regression (Royer et al. 2022). The pre-processed cortical time series were mapped to individual cortical surfaces, spatially smoothed (10-mm FWHM), and averaged within parcellation nodes. For the present study, we used the mean time series from 400 cortical parcels of the Schaefer 7-network atlas (200 per hemisphere) (Schaefer et al. 2018), for subsequent analyses. For quantitative T1, native-space images were co-registered to individual FreeSurfer anatomical space using boundary-based registration, without additional image preprocessing. Equivolumetric surfaces reconstructed between the pial and white matter boundaries were used to sample qT1 intensities at 14 cortical depths (Royer et al. 2022). We used the resulting 400 cortical qT1 depth-profiles and the corresponding microstructural similarity matrices from all participants (400 x 400; referred to as microstructural profile covariance (MPC) matrix), provided with the dataset for subsequent analyses. Participant-specific MPC matrices were computed by correlating parcel-wise intracortical qT1 intensity profiles across cortical regions using partial correlations, controlling for the mean cortex-wide intensity profile, followed by log transformation (Royer et al. 2022).

### Detrending of cortical microstructural profiles

Across the cerebral cortex, qT1 values generally decrease from the cortical surface towards the white matter boundary, reflecting increasing tissue myelin content towards deeper cortical depths, as lower qT1 values are generally associated with higher myelin content (Paquola et al. 2019). To minimise the influence of this linear variation in qT1 across cortical depth, detrending was performed separately for each participant and each of the 400 cortical regions. For each region, qT1 values sampled at 14 cortical depths were modelled using a linear regression with cortical depth (encoded from 1 to 14) as the predictor and an intercept. The residuals from this regression represented the detrended qT1 values at each cortical depth. Residual profiles were subsequently averaged across the 50 participants to obtain a group-level detrended qT1 profile for each cortical region.

### Microstructural gradient decomposition and community detection

The group-level microstructural profile covariance matrix (400 × 400) was obtained by averaging the participant-specific MPC matrices across all 50 participants. This matrix represents pairwise similarity in intracortical MS depth-profiles across the 400 cortical regions and was used to characterise the organisation of cortex. To identify the principal axes of variation in this high-dimensional similarity structure, gradient decomposition was performed on the group-level MPC matrix, as done in previous work (Paquola et al. 2019). Gradient decomposition was performed using the BrainSpace toolbox in MATLAB (Vos de Wael et al. 2020), employing diffusion map embedding with a normalised-angle affinity kernel to estimate 10 components. Gradient embedding provides a low-dimensional representation of the original matrix by positioning cortical regions according to the similarity of their MS similarity profiles. This approach captures continuous patterns of microstructural organisation, allowing the identification of dominant axes of variation across the cortex that may not be readily apparent from pairwise similarity relationships alone.

To identify discrete communities within the cortical microstructural organisation, we employed the Louvain community detection algorithm (Blondel et al. 2008). This algorithm identifies non-overlapping communities of cortical regions based on their similarity in MS organisation. Community detection was performed on the gradient-derived affinity matrix constructed using the first gradient (G1), which represents the principal axis of variation in the MS organisation. An affinity matrix was constructed from the G1 values using an exponential kernel, which assigns higher affinity to regions with more similar gradient values. Further, we specified the resolution parameter *γ* to its default value of 1. The resolution parameter controls the granularity of community detection, where lower values of (*γ* < 1) produce fewer, larger communities, whereas higher values (*γ* > 1) produce more, smaller communities. To account for the stochasticity of the algorithm, Louvain clustering was repeated across 1,000 random initialisations. The resulting partitions were then combined using consensus clustering, with a consensus threshold probability *τ* of 1. Thus, only pairs of regions assigned to the same community in all 1,000 initialisations were retained as co-assigned in the consensus matrix. The resulting consensus matrix was used to derive the final community partition, which was used to investigate the functional organisation and cytoarchitectural characteristics of the microstructurally defined cortical communities. Please note that throughout this study, the term “community” refers to microstructurally defined clusters, whereas “network” refers to canonical functional networks (Thomas Yeo et al. 2011).

### Functional connectivity estimation

To characterise cortical functional connectivity (FC) at rest, participant-specific FC matrices were estimated using a multiple linear regression approach based on partial dependence between regional time series (Wang et al. 2016; Jallepalli and Dang 2025). This approach quantifies the unique association between a pair of brain regions while controlling for the shared variance with all other regions in the network. For each participant, the mean resting-state fMRI time series of each region of interest *j* was modelled using the time series of all remaining cortical regions *i* ≠ *j* as simultaneous regressors (or predictors). Using ordinary least squares estimation procedure, we estimated the contribution of each region *i* to the temporal activity of the target region *j*, accounting for the influence of all other regions. The resulting regression coefficients provided a weighted measure *w_ij_* of the unique association between pairs of regions, with larger absolute coefficients indicating stronger conditional associations. This estimation procedure was repeated by treating each region in turn as the target variable, yielding a participant-specific matrix of regression coefficients (400 x 400). As the regional time series were mean-centred, no intercept term was included in the regression models.

### Group-level functional connectivity inference

Participant-level FC matrices, comprising regression coefficients, i.e. FC weights *w_ij_*, estimated across 50 participants, were subjected to group-level statistical analysis. For each target region, one-sample t-tests were performed across participants for each of its 399 connections with the remaining cortical regions to determine whether the corresponding FC weights differed significantly from zero. Multiple comparisons across the 399 connections for each target region were controlled using Bonferroni correction (*p* < 0.05/399). Connections surviving this threshold, irrespective of their sign (positive or negative), were retained and assigned a value of 1, while non-significant connections were assigned a value of 0. This procedure was repeated for all 400 target regions to obtain a group-level binary FC matrix. The binary FC matrix was symmetrised using an OR criterion, whereby a connection was retained if it was significant in either direction between a pair of regions, yielding an undirected adjacency matrix used in subsequent analyses.

### Functional connectivity within and between microstructurally defined communities

To assess whether cortical regions belonging to the same microstructurally defined community exhibit preferential functional connectivity, we quantified within- and between-community functional connectivity using the group-level undirected binary FC matrix. For each MS community, within-community FC density was calculated as the proportion of possible connections between regions belonging to that community that were present in the group-level FC matrix. Between-community FC density was calculated as the proportion of possible connections between regions assigned to different communities. Preferential within-community connectivity for individual communities was quantified as the difference between within- and between-community FC densities. Positive values indicate a greater density of functional connections within a MS community than between the two communities.

To determine whether the observed within-community connectivity preference exceeded that expected from the functional network degree distribution, we generated 1000 degree-preserving randomised networks using edge rewiring (Simpson et al. 2013; Mheich et al. 2020). This procedure preserved the degree of each node while randomising the network’s connection pattern. For each randomised network, within- and between-community FC densities and their difference were recalculated using the original MS community assignments. The observed difference values were then compared against the corresponding null distributions. Statistical significance was assessed using a one-tailed empirical permutation test at *p* < 0.05. This analysis tested whether the observed preferential within-community connectivity could be explained by the degree distribution of the functional network alone.

### Functional network architecture of microstructural communities

To characterise the functional organisation of the microstructurally defined communities, we examined their composition across canonical functional networks and compared their graph-theoretical properties using the group-level undirected binary functional connectivity matrix.

### Functional network composition

Each of the 400 cortical regions was assigned to one of seven canonical functional networks (visual, somatomotor, dorsal attention, salience/ventral attention, limbic, control, and default mode) and to one of the identified MS communities. For each MS community, the proportion of cortical regions belonging to each of the seven canonical functional networks was calculated relative to the total number of cortical regions (400). This representation quantified the contribution of each functional network to the overall cortical composition of MS communities, while also illustrating the relative sizes of the two communities.

### Graph-theoretical characterisation

To characterise the functional topology of the MS defined communities, we examined two complementary aspects of functional organisation: segregation and integration (Sporns 2013; Cohen and D’Esposito 2016). Functional segregation describes the extent of local interconnectedness among brain regions, whereas functional integration characterises the organisation of connections supporting communication across the cortex. We quantified these properties using complementary graph-theoretical measures, including local efficiency, mean nodal shortest-path distance, within-network degree, and participation coefficient. The local efficiency measured the efficiency of communication among a node’s neighbours following its removal, while nodal mean shortest-path distance quantified the average shortest-path distance from a given node to all other reachable nodes in the whole cortex. It reflects global integration by indicating how efficiently a node can communicate with the rest of the brain through shortest paths, with shorter distances suggesting greater integration. Additionally, participation coefficient (PC) quantified how evenly a node distributed its connections across the seven canonical functional networks, reflecting its between-network integrative role, whereas within-network degree (WND) quantified a node’s connectivity relative to other nodes within its own functional network. Graph-theoretical measures were calculated on the cortical FC network (group-level undirected binary adjacency matrix), and node values were compared among MS communities using independent-samples t-test at *p* < 0.05.

To further characterise the functional roles of regions within each microstructural community, cortical regions were classified according to their WND z-score (Z) and PC values calculated with respect to the seven canonical functional networks (Sporns et al. 2007; van den Heuvel and Sporns 2011). Four node classes were defined: Type 1 (Z < 0, PC < 0.5), Type 2 (Z > 0, PC < 0.5), Type 3 (Z < 0, PC > 0.5) and Type 4 (Z > 0, PC > 0.5), representing peripheral, provincial-hub, non-hub connector and connector-hub connectivity profiles, respectively, as done in previous work (van den Heuvel and Sporns 2011; Jallepalli and Dang 2025). Connector hubs are regions with numerous connections both within their own functional network and across multiple other networks. Non-hub connectors have a greater proportion of connections to other functional networks than to their own network. In contrast, provincial hubs are regions with numerous connections predominantly within their own functional network. The proportion of all 400 cortical regions belonging to each node class within each MS community was calculated to compare the distribution of functional node classes across all MS communities.

Further to validate, whether the observed topological organisation exceeded that expected from the degree distribution of the FC network, we used 1000 degree-preserving randomised networks. For each randomized network, graph-theoretical measures were recalculated, and the corresponding differences among communities were compared against their null distributions. Statistical significance was assessed using a one-tailed empirical permutation test at *p* < 0.05.

### Depth-dependent associations between functional topology and intracortical qT1

To examine the relationship between functional topology and intracortical microstructure, we estimated the independent associations of participation coefficient and within-network degree z-score with detrended qT1 across 14 cortical depths, separately for each microstructurally defined community. Examining the relationship between intracortical qT1 and functional topology helps establish how microstructural variations across cortical depth relate to the functional organisation of the cortical regions.

### Subject-level regression analysis

For each participant, cortical depth, and microstructural community, separate multiple linear regression models were fitted using the qT1 residual values of cortical regions belonging to the corresponding community. PC and WND were entered simultaneously as continuous predictors to estimate their independent associations with qT1 at each cortical depth. Both predictors were z-scored across the 400 cortical regions, providing a common scaling reference across communities. The design matrix comprised three predictors: PC, WND, and an intercept. Parameters were estimated using ordinary least squares estimation. This procedure yielded participant-specific regression coefficients for PC and WND at each of the 14 cortical depths within each MS community.

### Group-level regression coefficient analysis

To assess the consistency of the estimated associations across participants, the participant-specific regression coefficients were entered into second-level one-sample t-tests against zero, separately for PC and WND at each cortical depth and within each community. The group-level mean regression coefficients and their standard errors were calculated across participants to characterise the depth-dependent association profiles. PC and WND regression coefficients were directly compared within each community using paired-sample t-tests across participants to assess their relative associations with qT1. Multiple comparisons across the 14 cortical depths were controlled using the Bonferroni procedure, with statistical significance defined at *p* < 0.05.

### Cytoarchitectural characterisation of microstructural communities

The cerebral cortex exhibits a six-layered organisation, with variations in laminar differentiation forming the basis of cytoarchitectonic classification (García-Cabezas et al. 2020). Koniocortical regions are characterised by a prominent granular layer IV, eulaminate regions exhibit a differentiated six-layered architecture, while dysgranular and agranular regions show a reduced or absent layer IV. Given that these cytoarchitectonic classes differ in their laminar organisation, examining their representation within each microstructural community provides a complementary histological perspective for interpreting the depth-dependent qT1 profiles and their associations with functional topology. As an exploratory analysis, each of the 400 cortical regions was characterised by its representation across six cytoarchitectonic classes based on classification given in a recent work (García-Cabezas et al. 2020): koniocortical (Kon), eulaminate (Eul) III, eulaminate II, eulaminate I, dysgranular (Dys) and agranular (Agr), yielding a 400 × 6 composition matrix. The mean representation of each class was calculated separately for each MS community by averaging across its constituent regions. These values were expressed as percentages and visualised using radar plots to compare the cytoarchitectural profiles of the communities.

## Results

### Microstructural gradient decomposition and communities

Diffusion-map embedding of group-level MPC matrix (400 x 400; **Fig. 1A**), identified a set of continuous microstructural gradients, with the first gradient (G1) accounting for the largest proportion of the overall gradient variation (normalised eigenvalue contribution = 16.88%), followed by G2 (8.58%) and subsequent gradients (**Fig. 1B**). **Figure 1C** shows the spatial distribution of G1 across the cortical surface.

**Figure 1.**
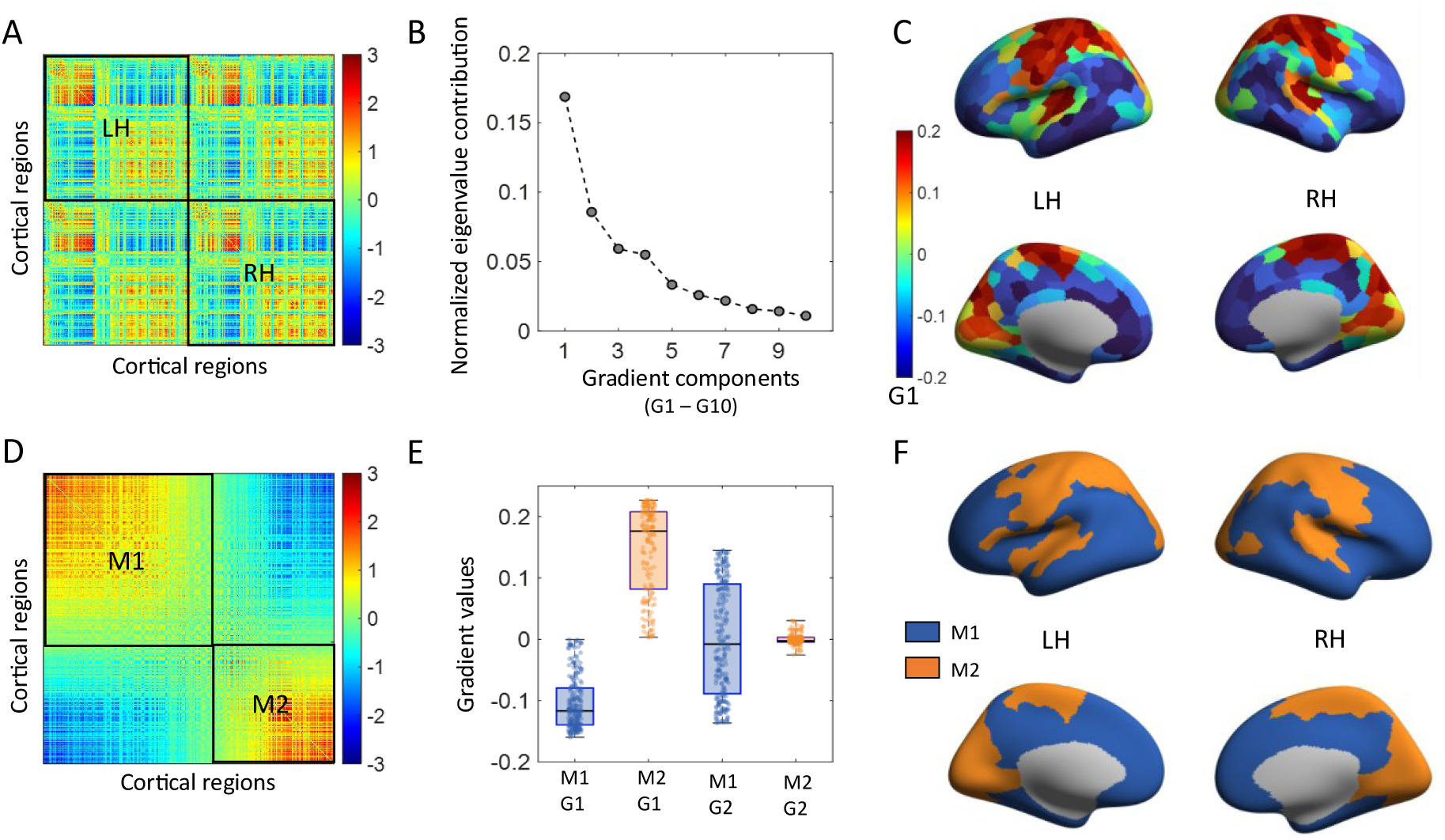
Microstructural gradient decomposition and cortical communities. (A) Group-level microstructural profile covariance (MPC) matrix representing pairwise similarity of intracortical microstructural profiles across 400 cortical regions, sorted as left hemisphere (LH) and right hemisphere (RH). (B) Normalised eigenvalue contributions of the first ten microstructural gradients (G1–G10). (C) Surface projection of the first microstructural gradient (G1) onto the left and right hemispheres, created using BrainNet Viewer toolbox (Xia et al. 2013). (D) Group-level MPC matrix reordered according to G1 scores, with cortical regions labelled according to their community assignments (M1 and M2). (E) Distribution of G1 and G2 scores across the two microstructurally defined communities. (F) Surface maps showing the spatial distribution of M1 and M2 across the left and right hemispheres.

Louvain community detection applied on the G1-derived affinity matrix identified two distinct microstructural communities: M1 and M2. **Fig. 1D** shows group-level MPC matrix, sorted according to increasing G1 scores. M1 comprised 233 cortical regions (58.25%), whereas M2 comprised 167 regions (41.75%). To characterise the distribution of the identified communities along the continuous microstructural gradients, we compared the G1 and G2 scores between M1 and M2 (**Fig. 1E**). M1 exhibited predominantly negative G1 values (mean ± SD = −0.11 ± 0.04), whereas M2 exhibited predominantly positive values (0.15 ± 0.07), reflecting their distinct positions along the first gradient (independent-samples t-test: *t*[398] = −43.37, *p* = 6.6 × 10⁻¹⁵³). In contrast, G2 values showed considerable overlap between the communities, with no significant difference between their means (*t*[398] = 0.07, *p* = 0.95). The spatial distribution of the two communities across the cortical surface is shown in **Fig. 1F**. Importantly, the identification of these two communities is consistent with previous work (Paquola et al. 2019). Further, we used these communities as a framework for investigating their functional organisation and cytoarchitectural characteristics.

### Preferential functional connectivity within microstructurally defined communities

The preferential within-community functional connectivity of each microstructurally defined community was quantified by comparing within-community and between-community FC densities using the group-level binary FC matrix (**Fig. 2A**). Both microstructurally defined communities exhibited preferential within-community functional connectivity relative to between-community connectivity. For M1, within-community FC density (0.03) exceeded between-community FC density (0.01), yielding a within–between difference of 0.02. Similarly, M2 showed greater within-community FC density (0.05) than between-community FC density (0.01), with a difference of 0.04. Both differences were significantly greater than expected under the degree-preserving network null models (M1: *p* = 0.02; M2: *p* = 0.02; **Fig. 2B**). These findings indicate that cortical regions belonging to the same microstructural community exhibit preferential functional connectivity, despite being distributed across distinct canonical functional networks. Thus, microstructurally defined communities capture an additional dimension of cortical organisation, linking regions with similar microstructural profiles through preferential functional connectivity that span multiple canonical functional networks.

**Figure 2.**
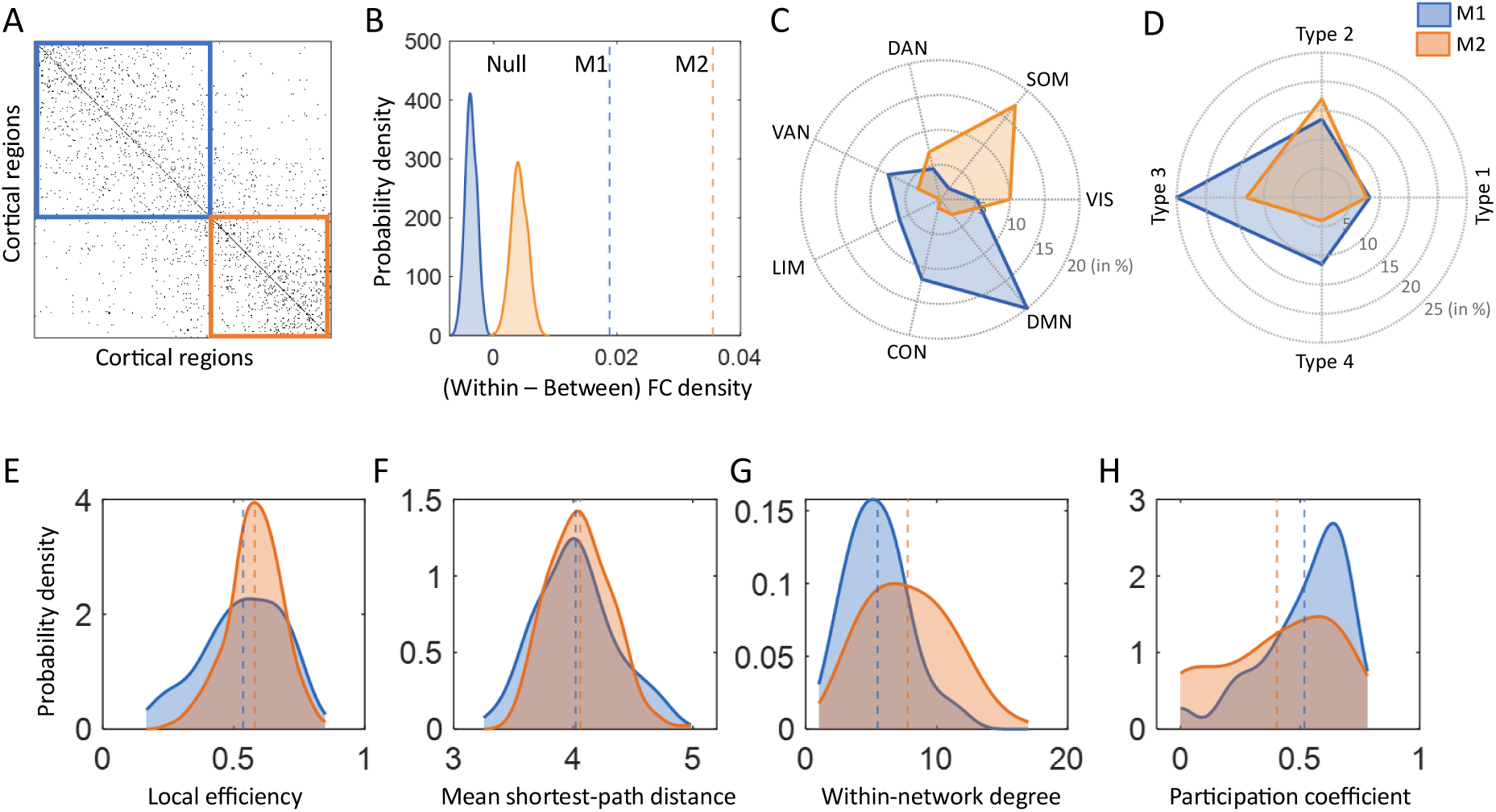
Functional connectivity and graph-theoretical organisation of microstructurally defined cortical communities. (A) Group-level binary functional connectivity matrix of the 400 cortical regions, with M1 and M2 regions outlined in blue and orange, respectively. (B) Kernel density estimates of the degree-preserving null distributions of the within–between functional connectivity density differences. Dashed vertical lines indicate the observed FC differences for M1 (blue) and M2 (orange). (C) Radar plot showing the percentage composition of M1 and M2 across the seven canonical functional networks: visual (VIS), somatomotor (SOM), dorsal attention (DAN), ventral attention (VAN), limbic (LIM), control (CON) and default mode (DMN). (D) Distribution of cortical regions across four functional node classes defined by within-network degree Z-score and participation coefficient; percentage composition shown for M1 and M2. (E–H) Kernel density distributions of nodal graph-theoretical measures for M1 (blue) and M2 (orange): (E) local efficiency, (F) mean nodal shortest-path distance, (G) within-network degree and (H) participation coefficient. Vertical dashed lines indicate the corresponding community means. Probability density is shown on the y-axis.

### Distinct functional organization of microstructural communities

The two microstructurally defined communities showed distinct patterns of canonical functional network representation (**Fig. 2C**). M1 (58.25% of cortical regions) was predominantly composed of default mode network (DMN; 20%), followed by control (CON; 11.75%), ventral attention (VAN; 8.25%) and limbic regions (LIM; 6.5%). In contrast, M2 (41.75% of cortical regions) showed a greater contribution from somatomotor regions (SOM; 17.25%) and visual regions (VIS; 10%), followed by dorsal attention regions (DAN; 7%). Notably, limbic regions were exclusively represented in M1, whereas somatomotor regions were predominantly represented in M2. Thus, although both microstructural communities comprised regions from multiple canonical functional networks, their relative network composition differed, with M1 showing greater representation of DMN and CON regions, whereas M2 showed greater representation of somatomotor and visual regions.

The two microstructural communities also differed in their topological organisation (**Fig. 2D–H**). Comparison of nodal graph-theoretical measures revealed differences between M1 and M2 in local efficiency (LE; M1: 0.53 ± 0.15 vs M2: 0.58 ± 0.10; t[398] = -3.29, p = 0.001), nodal mean shortest-path distance (M1: 4.02 ± 0.33 vs M2: 4.06 ± 0.26; t[398] = -1.24, p = 0.22), within-network degree (WND; M1: 5.49 ± 2.31 vs M2: 7.78 ± 3.20; t[398] = -8.32, p = 1.45 x 10^-15^) and participation coefficient (PC; M1: 0.52 ± 0.18 vs M2: 0.40 ± 0.24; t[398] = 5.40, p = 1.17 x 10^-7^). Specifically, M2 exhibited higher local efficiency and within-network degree than M1, indicating greater local functional segregation and within-network functional connectivity. In contrast, M1 showed higher participation coefficients, suggesting a more prominent role in distributing functional connections across canonical networks. Although nodal mean shortest-path distance was numerically lower in M1, the difference between communities was not significant. The null distributions of the M1–M2 differences for all four graph-theoretical measures, shown in the Supplementary Figure (**Fig. S1**), indicated that the observed differences were significant relative to the degree-preserving null networks (all at *p* < 0.001 using empirical permutation test). This null-model comparison assesses whether the observed differences between M1 and M2 exceed those expected from degree-preserving random networks and is distinct from the direct statistical comparison of nodal measures between the two communities. Together, these findings highlight distinct patterns of functional organisation, with M1 exhibiting greater between-network participation and M2 showing stronger local and within-network connections.

The distribution of the four functional node classes also differed between M1 and M2 (**Fig. 2D**). Relative to all 400 cortical regions, M1 contained 8.25% peripheral nodes (Type 1), 13.5% provincial-hub nodes (Type 2), 25% connector nodes (Type 3) and 11.5% connector-hub nodes (Type 4). In comparison, M2 contained 7.75% peripheral nodes, 17% provincial-hub nodes, 13% connector nodes and 4% connector-hub nodes. Thus, M1 showed a greater representation of non-hub connector and connector-hub regions, whereas M2 showed a greater representation of provincial-hub regions. These observations provide a descriptive characterisation in support of the functional roles represented within each microstructural community.

Taken together, these findings demonstrate that the two microstructurally defined communities, although distributed across multiple canonical functional networks, exhibit distinct patterns of functional organisation. Both communities showed preferential within-community functional connectivity, indicating that their microstructurally similar regions were preferentially interconnected. However, they differed in their nodal graph-theoretical properties and in the representation of functional node classes. These findings suggest that microstructurally defined communities capture an organisational dimension of the cortex that is not fully explained by conventional functional network boundaries. Rather, they provide a complementary framework for characterising how cortical regions with similar microstructural profiles are functionally interconnected and occupy different roles in cortical functional organisation.

### Depth-dependent associations between functional topology and intracortical microstructure

Given the distinct functional topological composition of the two microstructurally defined communities, we next examined how between-network participation and within-network connectivity were associated with intracortical qT1 depth profiles (**Fig. 3A**). Participation coefficient and within-network degree of cortical regions were entered simultaneously into depth-wise regression models, allowing their independent associations with qT1 to be characterised within each community and at each cortical depth. **Figure 3B** illustrates the relationship between PC and WND across cortical regions of a microstructural community, showing a negative correlation between the two connectivity measures (M1: *r* = -0.70, *p* = 1.31 x 10^-35^; M2: *r* = -0.85, *p* = 1.83 x 10^-47^).

**Figure 3.**
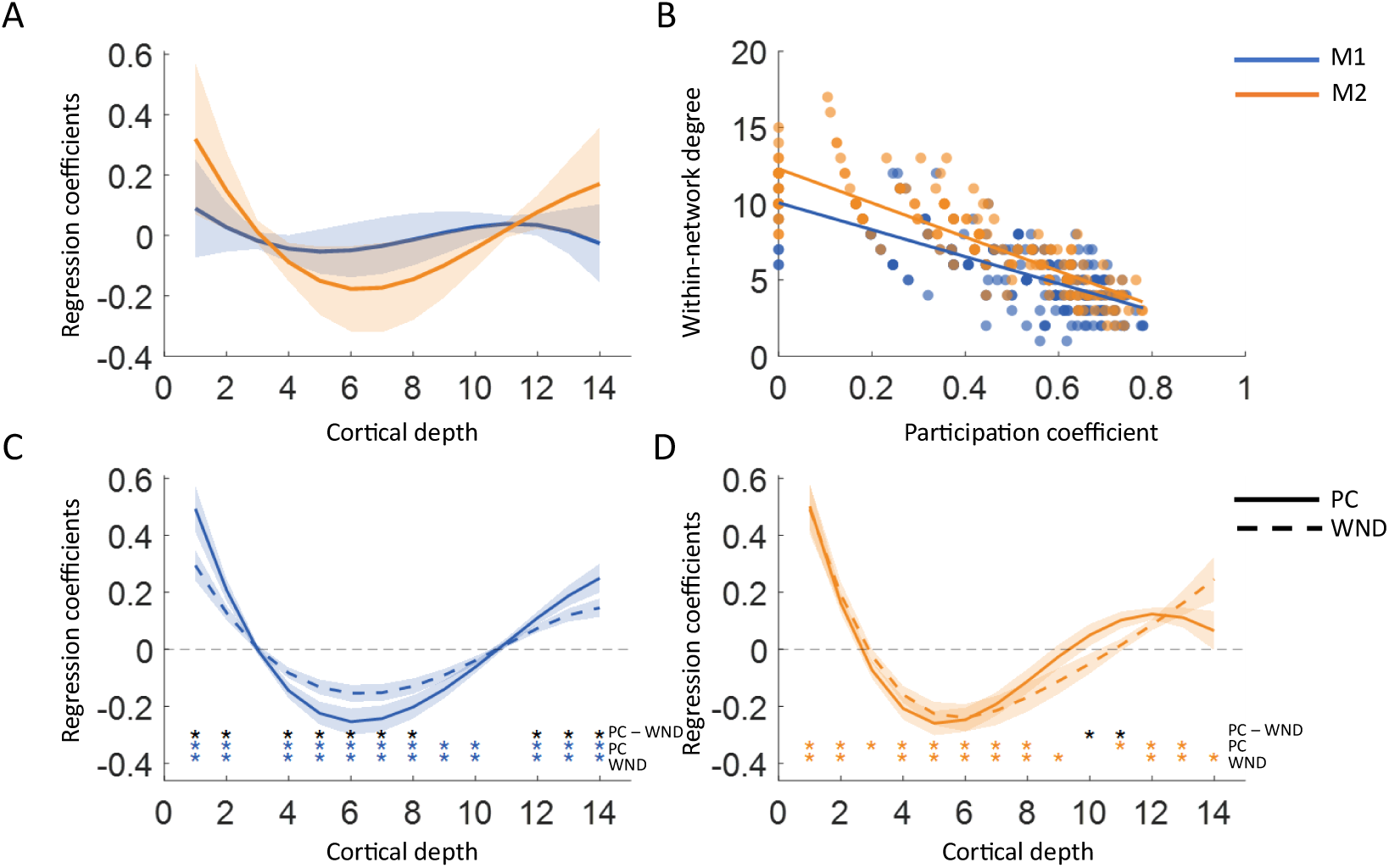
Depth-dependent associations between functional topology and intracortical qT1. (A) Group-level regression coefficient profiles across 14 cortical depths for the two microstructurally defined communities, M1 (blue) and M2 (orange). Shaded regions indicate the standard error across participants. (B) Relationship between participation coefficient (PC) and within-network degree (WND) across cortical regions in M1 (blue) and M2 (orange). (C, D) Group-level regression coefficients for PC (solid lines) and WND (dashed lines) across 14 cortical depths in M1 (C) and M2 (D), respectively. Shaded regions indicate the standard error across participants. Markers below the curves indicate cortical depths at which regression coefficients differed significantly from zero (coloured markers) or paired comparisons between PC and WND coefficients were significant (black markers).

For M1, regression coefficients for PC and WND were significantly different from zero across the majority of cortical depths (Bonferroni-corrected *p* < 0.05; **Fig. 3C**). At the group level, PC and WND exhibited broadly U-shaped depth-dependent beta (regression coefficient) profiles, reflecting their respective associations with qT1 as measures of between-network and within-network connectivity. At superficial (depths 1–3) and deeper cortical depths (12–14), positive beta values indicated that greater connectivity was associated with higher qT1 values, potentially reflecting tissue properties such as greater water content or lower macromolecular or myelin-related contributions (Piredda et al. 2021; Van Der Weijden et al. 2023). Conversely, negative beta values at intermediate depths (4–11) indicated that greater connectivity was associated with lower qT1. Notably, PC showed significantly different betas than WND across much of the cortical depth profile, particularly at superficial (1–2), intermediate (4–8), and deeper depths (12–14) (all corrected *p* < 0.05; see **Supplementary Table S1**). This suggests that intracortical qT1 in M1 is more strongly associated with the between-network connectivity of cortical regions than with their within-network connectivity across these cortical depths.

Similarly, for M2, regression coefficients for both PC and WND were significantly different from zero at the majority of cortical depths (Bonferroni-corrected *p* < 0.05; **Fig. 3D**), with broadly U-shaped depth-dependent beta profiles. However, their relative contributions differed: PC and WND showed comparable betas across superficial (1–3), intermediate (4–9), and deeper (12–14) cortical depths, whereas at depths 10–11, WND exhibited a significantly different and greater association with qT1 than PC (all corrected *p* < 0.05; see **Supplementary Table S1**). This suggests a relatively greater correspondence between intracortical microstructure and the within-network connectivity of cortical regions in M2.

Together, these findings indicate that the association between functional topology and intracortical microstructure varies across cortical depth and between the two microstructural communities. Although both measures of connectivity showed significant associations with qT1, their relative contributions differed: in M1, qT1 was more strongly associated with functional integration (cross-network participation), whereas in M2, it showed a relatively stronger association with functional specialization (within-network connectivity), particularly at intermediate cortical depths.

### Distinct cytoarchitectural composition of microstructural communities

The two microstructurally defined communities exhibited distinct cytoarchitectural compositions (**Fig. 4**). M1 was predominantly composed of Eul-II regions (40.15%), followed by Eul-III (24.25%) and Eul-I (21.33%), with smaller contributions from agranular (8.57%) and dysgranular (5.40%) regions. Koniocortical regions were minimally represented (0.30%). In contrast, M2 showed a predominance of Eul-III regions (48.80%), followed by Eul-II (32.27%) and koniocortical regions (14.57%), while Eul-I (2.77%), agranular (1.30%) and dysgranular (0.28%) regions were minimally represented. These profiles suggest that M1 encompasses a broader range of cytoarchitectural types, spanning more differentiated eulaminate architectures as well as dysgranular and agranular cortex. In contrast, M2 is more strongly characterised by Eul-III and koniocortical architectures, with limited representation of less differentiated cortical types. Thus, the two communities differ not only in their functional organisation and depth-dependent qT1 profiles but also in their underlying cytoarchitectural composition, providing a complementary anatomical perspective on their distinct structural organisation.

**Figure 4.**
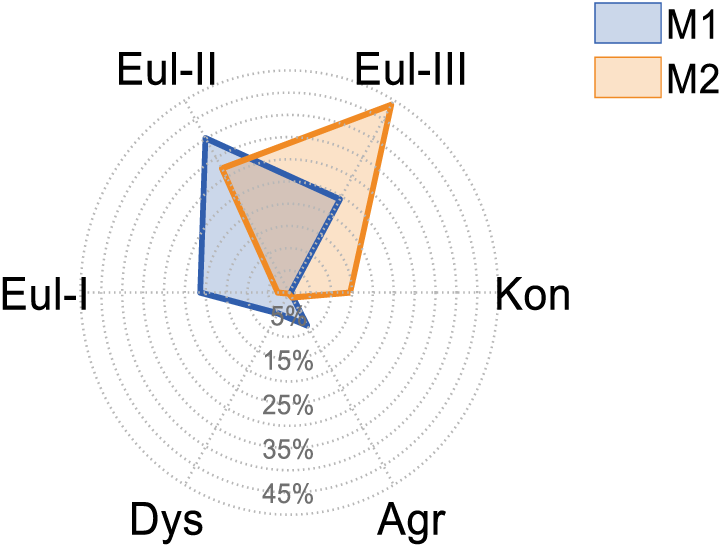
Cytoarchitectural composition of microstructurally defined cortical communities. Radar plot showing the percentage representation of six cytoarchitectonic classes in M1 (blue) and M2 (orange): koniocortical (Kon), eulaminate III (Eul-III), eulaminate II (Eul-II), eulaminate I (Eul-I), dysgranular (Dys) and agranular (Agr). Percentages represent the mean class composition across cortical regions within each community.

## Discussion

The present study demonstrates that cortical communities defined by intracortical microstructural profile similarity exhibit a distinct functional organisation that extends across conventional functional network boundaries. The two communities showed preferential within-community functional connectivity, distinct graph-theoretical properties, depth-dependent associations between functional topology and qT1, and different cytoarchitectural compositions. These findings suggest that microstructural similarity captures an additional dimension of cortical organisation that complements established functional network frameworks.

Previous studies have demonstrated relationships between cortical microstructure and macroscale functional organisation. Paquola et al. (2019), for example, showed that microstructural and functional gradients become increasingly dissociated in transmodal regions, highlighting the limitations of assuming a direct correspondence between these organisational axes. Other studies have related functional connectivity and network topology to cortical architecture, including laminar differentiation (Wylie et al. 2015), gene-expression profiles associated with cortical layers (Vértes et al. 2016), and cytoarchitectonic organisation (Zhang et al. 2020; Meng et al. 2022). More recently, Paquola et al. (2025) demonstrated substantial microarchitectural heterogeneity within the default mode network. Building on this work, our study examines functional organisation from a different starting point: rather than defining regions according to their functional connectivity, we identify communities through intracortical microstructural profile similarity and subsequently characterise their functional organisation.

A central finding is that regions belonging to the same microstructural community exhibit preferential functional connectivity, despite being distributed across multiple canonical functional networks. This suggests that conventional functional network boundaries do not fully capture the organisation of functional connections among regions with similar microstructural profiles. Importantly, the two communities were not equivalent to individual functional networks. M1 was predominantly represented by default mode and control regions, whereas M2 contained a greater representation of somatomotor and visual regions. Their preferential within-community connectivity therefore identifies an additional pattern of functional organisation that cuts across canonical network assignments. This provides evidence for a structured correspondence between microstructural similarity and functional coupling, without implying that one directly determines the other.

The graph-theoretical findings further reveal contrasting functional topological profiles. M1 exhibited higher participation coefficients, indicating a greater distribution of connections across canonical functional networks, whereas M2 showed higher within-network degree and local efficiency, reflecting stronger within-network connectivity and local segregation. The greater representation of connector-like regions in M1 and provincial-hub regions in M2 is consistent with these differences. Together, these observations suggest that microstructurally defined communities differ in how their constituent regions participate in large-scale functional integration and local functional organisation. This extends previous work relating cortical architecture to network topology (Rubinov and Sporns 2010; Vértes et al. 2016; Zhang et al. 2020) by examining these properties within communities defined independently through microstructural similarity.

The depth-dependent qT1 analysis provides an additional perspective on these functional differences. Both participation coefficient and within-network degree showed depth-dependent associations with qT1, with broadly U-shaped regression profiles. This indicates that the relationship between functional topology and intracortical tissue properties varies across cortical depth rather than reflecting a uniform association throughout the cortical ribbon. The differences between M1 and M2 further suggest that the relationship between functional integration, within-network connectivity and intracortical microstructure is not identical across the two communities. However, qT1 is sensitive to several tissue constituents, including myelin-related properties and water content, and cannot be interpreted as a specific measure of myelin (Piredda et al. 2021; Van Der Weijden et al. 2023).

The cytoarchitectural analysis provides complementary anatomical context for these observations. M1 showed a broader representation across eulaminate classes, together with greater contributions from dysgranular and agranular regions, whereas M2 was predominantly characterised by Eul-III and koniocortical regions. These profiles indicate that the communities encompass different distributions of laminar architecture, consistent with the broader principle that cortical regions vary substantially in their cytoarchitectonic organisation (García-Cabezas et al. 2020). Nevertheless, these descriptive differences do not establish that cytoarchitecture accounts for the observed functional topology or qT1 associations.

Several limitations warrant consideration. The communities were derived from a group-averaged MPC matrix in 50 participants, and their reproducibility in independent samples remains to be established. Functional connectivity was restricted to cortical regions, precluding conclusions about cortico-subcortical organisation. Furthermore, the cytoarchitectural analysis was descriptive, and the associations between qT1 and functional topology do not establish a specific histological mechanism. Future studies combining individual-level community identification, multimodal imaging and histological validation could establish the generalisability and biological basis of these relationships.

In conclusion, cortical communities defined by intracortical microstructural similarity exhibit preferential functional connectivity, distinct functional topological profiles, depth-dependent associations with qT1 and different cytoarchitectural compositions. These findings demonstrate that microstructural similarity provides a complementary framework for characterising functional organisation beyond conventional functional network boundaries. Integrating microstructural, functional and cytoarchitectural perspectives may therefore provide a more comprehensive understanding of the organisation of the human cortex.

## Supplementary Material

### Degree-preserving null-model analysis of graph-theoretical measures

**Figure S1.**
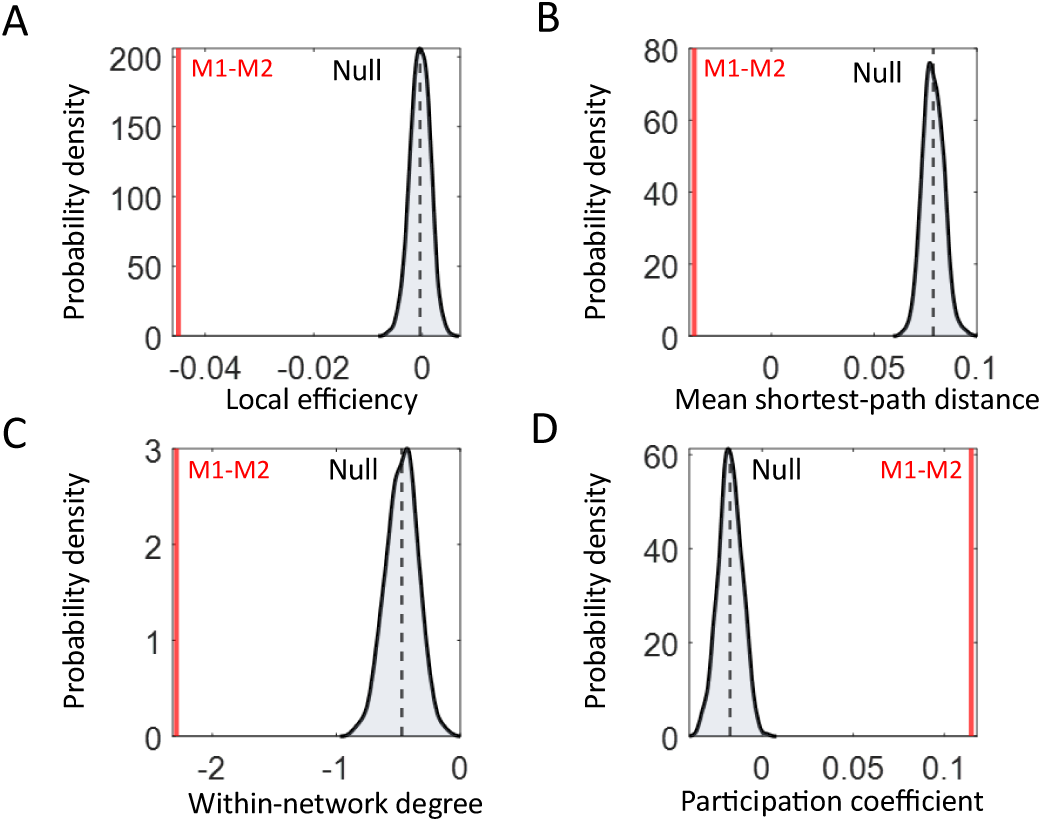
Degree-preserving null distributions of graph-theoretical differences between microstructurally defined communities. Kernel density estimates of the null distributions of M1–M2 differences in (A) local efficiency, (B) mean nodal shortest-path distance, (C) within-network degree and (D) participation coefficient, obtained from 1,000 degree-preserving randomised networks. Vertical dashed lines indicate the observed differences between M1 and M2. Probability density is shown on the y-axis.

### Regression coefficient comparisons across cortical depths

**Table S1.** Paired comparisons of regression coefficients for participation coefficient and within-network degree across cortical depths in microstructurally defined communities.

|  | **M1** |  | **M2** |  |
| **Depth** | ***T[49]* (PC– WND)** | ***P* (corrected)** | ***T[49]* (PC– WND)** | ***P* (corrected)** |
|---|---|---|---|---|
| **1** | 3.4718 | 0.0011 | 0.1429 | 0.8869 |
| **2** | 2.5766 | 0.0130 | -0.6472 | 0.5205 |
| **3** | -0.3467 | 0.7303 | -1.4861 | 0.1437 |
| **4** | -3.5850 | 0.0007 | -1.5367 | 0.1308 |
| **5** | -3.3432 | 0.0016 | -0.8814 | 0.3824 |
| **6** | -2.8947 | 0.0057 | -0.1509 | 0.8807 |
| **7** | -2.4892 | 0.0162 | 0.4155 | 0.6796 |
| **8** | -2.1287 | 0.0383 | 0.9513 | 0.3461 |
| **9** | -1.7932 | 0.0791 | 1.5064 | 0.1384 |
| **10** | -1.2047 | 0.2341 | 2.1090 | 0.0401 |
| **11** | 0.5766 | 0.5669 | 2.7790 | 0.007 |
| **12** | 2.2988 | 0.0258 | 1.6844 | 0.0985 |
| **13** | 2.3397 | 0.0234 | -1.0661 | 0.2916 |
| **14** | 2.3769 | 0.0214 | -1.9809 | 0.0532 |

## Authors’ contributions

Conceptualization – SS and SD; Data curation – SS; Analysis – SS and SD, Writing – SS and SD; Review & Editing – SS, and SD.

## Acknowledgements

The authors acknowledge use of open AI tools for language refinement.

## Funding

No funding available.

## Conflict of interests

The authors declare no competing interests.

## Data and code availability

The data used in this study are publicly available. Source data and custom analysis code supporting the findings are available from the corresponding author upon reasonable request.

## Notes

https://portal.conp.ca/dataset?id=projects/mica-mics

### Competing Interest Statement

The authors have declared no competing interest.

